# Accounting for low mass and morphological variation in the quantification of hair cortisol

**DOI:** 10.64898/2026.12.14.773980

**Authors:** Paloma Contreras, Yemko Pryor, Samantha Muller, Jacinta C. Beehner, Tina Lasisi

**Author notes:** Corresponding author. *Email address:* (Tina Lasisi). Universidad de Concepción, Concepción, Chile (Paloma Contreras).

## Abstract

Hair cortisol concentration (HCC) is widely used as a biomarker of long-term hypothalamic–pituitary–adrenal (HPA) axis activity, yet two assumptions behind ELISA-based HCC are rarely tested: that adding a cortisol spike can rescue low-mass samples, and that equal hair masses are equivalent samples across individuals. We tested both using repeated scalp hair samples from four adult women with different hair morphology (37 experimental and 24 validation samples). Analytical validation met standard criteria (mean recovery 91 *±* 11%; mean intra-assay CV 2.6%; inter-assay CV 2.1%). The spike-and-subtraction method, developed for neonatal hair, did not recover endogenous cortisol in adult samples when a high-concentration spike (3,200 pg/mL) was used: spiked dilutions clustered with the spike-alone control regardless of their starting concentration. A diluted spike (400 pg/mL) preserved differences between samples, indicating that spike concentration must be calibrated for each application. Equal masses did not behave equally. A 20 mg sample from one participant fell within the assay range, while the same mass from another fell outside it and returned a biologically implausible value (6,321 pg/mg) after a 1:256 dilution. Strand counts at a given mass differed widely between participants, and once samples were standardized to 3 cm proximal strands, that participant’s 4–16 mg samples fell within the standard curve. Mass-normalized concentrations declined with increasing mass in two participants, indicating mass-dependent bias. We recommend that HCC studies report hair morphology, assess assay linearity for each individual, and re-validate spike protocols before applying them to new populations.

## 1. Introduction

Hair cortisol concentration (HCC) has become a widely used biomarker for assessing long-term hypothalamic–pituitary–adrenal (HPA) axis activity in human subjects across a number of disciplines, including psychology, epidemiology, and human biology. Unlike blood, saliva, or urine, which capture short-term cortisol fluctuations and are strongly influenced by circadian rhythms, hair cortisol provides a retrospective and non-invasive measure of cumulative cortisol exposure over weeks to months. This property, as well as its ease of collection, has made HCC particularly attractive for studying chronic stress in field-based, clinical, and population-level research settings.

Cortisol is a glucocorticoid hormone secreted by the adrenal cortex in response to physical and psychological stressors and plays a central role in maintaining homeostasis through its effects on metabolism, immune function, and behavior (Sapolsky et al., 2000). Cortisol is thought to become incorporated into growing hair through multiple pathways (Stalder and Kirschbaum, 2012), including passive diffusion from peripheral circulation, depositions of sweat and sebum (Abdulateef, 2021), and local synthesis within the hair follicle (Ito et al., 2005). Because cortisol is incorporated into the hair shaft during active growth and retained as the fiber elongates, it is often interpreted as reflecting integrated cortisol exposure over defined temporal windows. However, this interpretation has been debated for decades, as variation in hair growth rate, environmental exposures, and sampling procedures can influence measured cortisol concentrations and the temporal windows they are assumed to reflect (LeBeau et al., 2011).

Despite these uncertainties, the use of HCC as a biomarker continues to expand. The reliability of HCC measurements depends on two methodological steps: the extraction of cortisol from the hair matrix and the subsequent quantification of cortisol concentrations. Quantification is most commonly done using liquid chromatography–mass spectrometry (LC-MS), the analytical gold standard, or enzyme-linked immunosorbent assays (ELISAs). ELISAs are relatively inexpensive, accessible, and sufficiently sensitive for the concentrations typically observed in hair (Slominski et al., 2015). In contrast, the procedures used to extract cortisol from hair prior to assay are far less standardized (Maher et al., 2025). Most protocols derive from early methanol-based extraction methods (e.g., Meyer et al., 2014), but these methods have been applied to samples spanning a wide range of hair masses, from approximately 1.25 to 200 mg (Maher et al., 2025), with relatively little systematic validation (Martins-Silva et al., 2025).

A central, but rarely tested, assumption in HCC research is that equal masses of hair represent equivalent biological samples. In nearly all studies, cortisol concentrations are normalized by hair weight (e.g., pg/mg), implicitly assuming that equal masses of hair contain comparable biological material across individuals. However, hair fibers vary substantially in their cross-sectional geometry (diameter, density, and curvature), so the same mass of hair may contain very different numbers of strands across individuals, potentially altering both the amount of cortisol extracted and how the sample behaves during assay. Although some studies include coarse categories of hair type as a covariate, these classifications often obscure the continuous variation present in hair morphology and are rarely based on quantitative measurements (Koch et al., 2024; Lasisi et al., 2016). As a result, comparisons based solely on mass-normalized HCC may conflate biological variation with differences in hair morphology.

Hair morphology differences become especially consequential in the context of low-mass samples (*<* 20 mg), where they compound existing quantification challenges. Low sample mass increases the proportion of material lost during sample preparation, therefore increasing measurement uncertainty (Karlén et al., 2011). Low sample weight has also been associated with systematic measurement error, including inflated cortisol concentrations (Moody et al., 2023). Additionally, cortisol concentrations may fall near or below the assay’s lower limit of detection, potentially resulting in higher sample exclusion rates, and limited hair availability often prevents repeated measurements.

One proposed strategy for measuring cortisol in low-mass samples is the spike-and-subtraction method, in which a known quantity of cortisol standard is added to the sample to shift measurements to a reliable portion of the assay’s dynamic range (Nist et al., 2020). In principle, the contribution of the spike can then be subtracted to estimate the endogenous cortisol concentration. Nist et al. (2020) developed such a protocol for low-mass neonatal hair samples, combining double methanol extraction with the addition of a cortisol spike directly to ELISA wells, and reported measurable cortisol concentrations from samples as small as 0.4 mg. However, the approach relies on assumptions that have not been systematically evaluated for adult hair samples: that the spike contributes additively and independently of the endogenous cortisol signal, and that the assay response remains linear across the resulting concentration range. These assumptions may not hold if matrix effects or non-linear assay behavior alter antibody binding. In addition, neonatal hair differs substantially from adult hair in structure, growth dynamics, and potentially in cortisol incorporation pathways.

In the present study, we test two central methodological assumptions. First, we test whether the spike-and-subtraction method allows for meaningful estimation of endogenous cortisol concentrations in low-mass adult hair samples, that is, whether the spike can reveal the underlying cortisol signal without overwhelming endogenous variation. Second, we investigate whether inter-individual differences in hair morphology (such as strand thickness and mass) undermine the comparability of HCC measurements across individuals, and whether using the same number of strands from different individuals provides a better biological unit than using the same sample weight.

To address these questions, we (1) evaluated spike performance across serial dilutions, (2) compared assay behavior across individuals with distinct hair characteristics, and (3) quantified the relative contributions of hair mass and hair strand number to observed assay binding patterns. We focused on adult hair samples spanning a range of masses commonly encountered in field and clinical research.

## 2. Methods

### 2.1. Sample collection and preparation

Hair samples were collected from four adult participants recruited from the laboratory (all cisgender women, aged 29–42, with different hair morphology; Table S2) to allow repeated sampling across multiple hair masses. We collected and processed a total of 37 samples for experiments and 24 for validation. All participants provided written informed consent, and the study was approved by the University of Michigan Institutional Review Board (HUM00282062).

Hair collection and processing followed Meyer et al. (2014) with minor modifications; we refer to this as the “traditional mass-based method” for the rest of this study. Hair was collected from the occipital region of the scalp, which has been recommended for standardized endocrine hair sampling (Huthsteiner et al., 2025). Only the proximal 3 cm were used, as in most studies (Martins-Silva et al., 2025). Cutting and handling of hair samples was done on a bench covered with an anti-static mat to reduce sample loss. Samples were stored in 20 mL glass vials in a dry, dark environment and processed within one month of collection. Hair samples were first washed to remove external contaminants by adding 3 mL of 70% isopropanol, shaking by hand at room temperature for 3 minutes, and decanting the solvent without loss of hair material. We repeated this washing step twice and left the sample to dry at room temperature for 48 hours. The dried samples were weighed using an analytical balance (VWR-203B2; readability and repeatability 0.001 g, linearity 0.002 g, as reported by the manufacturer) and moved to a clean 2 mL reinforced tube with 6 ceramic beads (2.8 mm). Samples were pulverized using a FastPrep-24 bead beater to ensure homogeneity. Each sample was run 6 times in the FastPrep-24 cryogenic adaptor, using a maximum of 20 mg of dry ice, a speed of 6.0 m/s, and cycles of 60 seconds. Samples were spun after each pulverizing cycle to detach hair strands from the tube cap and move them to the lower portion of the tube.

### 2.2. Cortisol extraction

We used a double methanol-based extraction. Briefly, 0.8 mL of HPLC-grade methanol was added to the sample and kept at room temperature with constant agitation for 24 hours. For this incubation period, we placed the samples horizontally in a rotator to ensure homogeneous exposure of the sample to methanol and to avoid hair sticking to the upper section of the tube walls. Samples were centrifuged for 10 minutes at 11,000 rpm to create a pellet at the bottom of the tube. Then, 0.4 mL of the supernatant was pipetted off to a clean 2 mL microcentrifuge tube and left to dry under the laboratory hood at room temperature. The extraction was repeated using the initial tube with the hair pellet, this time adding 0.6 mL methanol. After 22–24 hours and centrifugation, 0.6 mL of methanol was moved to the microcentrifuge tube containing the extract from the previous day. All tubes were left under the laboratory hood at room temperature until dry (40–48 hours). The dried extract was then reconstituted in 220 µL of the assay buffer included in a competitive, high-sensitivity, commercially available ELISA kit (Arbor Assays, DetectX, K003-H) and frozen at *−*20 °C until assayed.

### 2.3. ELISA quantification

The assays were performed according to the manufacturer’s instructions. Plates were washed using a microplate washer (BioTek EL405), and absorbance was read at 450 nm using a microplate reader (BioTek Synergy). Each sample was analyzed in duplicate. A standard curve was generated on each plate using the manufacturer’s cortisol standard (3,200 pg/mL), serially diluted seven times by a factor of two in assay buffer, with each concentration assayed in duplicate wells. A four-parameter logistic curve was fitted to the standards in MyAssays software, and sample cortisol concentrations were interpolated from it. The manufacturer reports a sensitivity of 27.6 pg/mL, a limit of detection of 45.4 pg/mL, and antibody cross-reactivity with dexamethasone (18.8%), prednisolone (1-dehydrocortisol; 7.8%), corticosterone and cortisone (both 1.2%).

### 2.4. Analytical validation

We assessed precision, recovery and parallelism to confirm the assay’s analytical validity. Intra-assay coefficients of variation (CVs) were calculated from sample duplicates. To assess inter-assay variation, a large, homogenized pool of hair collected from a single individual was included across different assay runs. Data points with a CV exceeding 15% between duplicates, or binding percentages above 80 or below 20, were excluded from the analysis. Parallelism was evaluated by comparing serial two-fold dilutions of 10 mg and 20 mg extracts from Subject 1 to the assay standard curve, using an ANOVA to compare nested linear models with and without group as an interaction term, with binding percentage as the response variable and log dilution factor as the predictor. Recovery was assessed by comparing observed and expected cortisol concentrations across a serial dilution of a spiked 20 mg hair extract. Expected concentrations were calculated for each dilution by summing half the unspiked sample concentration (accounting for the reduced sample volume in spiked wells) and the empirically measured spike concentration (400 pg/mL stock diluted 1:2 in assay buffer). Recovery was calculated as the ratio of observed to expected concentration. All statistical analyses were conducted in R version 4.5.3 (R Core Team, 2026).

### 2.5. Experimental design

#### 2.5.1. Spike-and-subtraction method

To evaluate whether the spike-and-subtraction method can recover endogenous cortisol concentrations, we first extracted cortisol from two 10 mg hair samples, comparable to the highest-mass samples in the neonatal protocol of Nist et al. (2020). Both extracts were reconstituted in 220 µL of assay buffer. One extract was used to estimate the “true” endogenous cortisol concentration by loading extract and assay buffer into ELISA wells in a 1:1 ratio, without spiking (six replicates). The second extract was serially diluted (five two-fold dilutions) to generate a range of endogenous cortisol concentrations spanning the assay curve; these dilutions were loaded into wells and spiked with standard 1 (3,200 pg/mL) in a 1:1 ratio. The true value of the spike was established in the same way, adding standard 1 and assay buffer to wells in a 1:1 ratio (six replicates).

We repeated this approach with a diluted spike (standard 4, 400 pg/mL) on 10 mg and 20 mg samples, to evaluate the consistency of the method across two masses. As before, we produced true values for the spike and for each unspiked sample (six replicates each), then serially diluted the remaining extracts by a factor of two five times, loaded the dilutions, and spiked them with standard 4 in a 1:1 ratio.

To calculate final cortisol concentrations (pg/mg), we modified the approach of Nist et al. (2020): we subtracted the expected contribution of the spike from the observed concentration before adjusting for sample weight, extraction ratio, and buffer volume. The expected spike concentration in each well was

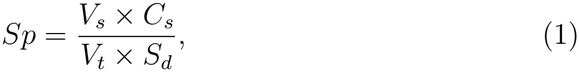

and the final concentration was

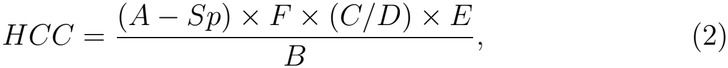

with all symbols defined in Table 1.

**Table 1:** Variable definitions for hair cortisol concentration calculations.

| Symbol | Definition | Units |
|---|---|---|
| *Spike contribution* |  |  |
| *V<sub>s</sub>* | Volume of cortisol spike added | mL |
| *C<sub>s</sub>* | Concentration of cortisol standard | pg/mL |
| *V<sub>t</sub>* | Total volume in well or tube | mL |
| *S<sub>d</sub>* | Dilution factor of spike | – |
| *Sp* | Estimated spike contribution to measured concentration | pg/mL |
| *Hair cortisol concentration* |  |  |
| *A* | Cortisol concentration from assay output | pg/mL |
| *B* | Weight of hair subjected to extraction | mg |
| *C* | Volume of methanol added to powdered hair | mL |
| *D* | Volume of methanol recovered and dried down | mL |
| *E* | Volume of assay buffer used to reconstitute dried extract | mL |
| *F* | Dilution factor of sample | – |
| *N* | Number of hair strands in the sample | – |
| *HCC*, *HCC<sub>w</sub>* | Hair cortisol concentration (weight-normalized) | pg/mg |
| *HCC<sub>strand</sub>* | Hair cortisol concentration (strand-normalized) | pg/strand |

#### 2.5.2. Traditional mass-based method

To assess whether the traditional mass-based method behaves consistently across individuals, we applied the standard extraction and ELISA protocol (without spiking) to separately pooled hair samples from two participants (Subjects 1 and 3) using identical 20 mg masses. We expected equivalent hair masses to show comparable assay behavior across individuals.

#### 2.5.3. Strand-based method

To examine whether hair strand number influences assay behavior independently of hair mass, we counted individual strands in a subset of samples. The proximal ends of the strands were aligned on tape so that each fragment was as close to 3 cm in length as possible, and shorter strands were removed. Strands were cut using a manual toggle press (PanaVise 502 Precision, Pana-Press), removed from the tape, washed as described above, and counted and weighed after drying. We obtained samples of 25, 50, 75 and 100 strands from all four subjects; the number of replicates varied, for a total of 28 samples across all individuals and conditions (Table S1). Final concentrations were normalized by sample weight and by strand count:

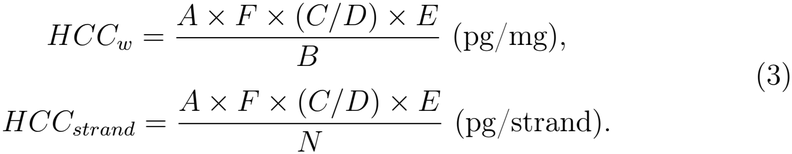

## 3. Results

Analytical validation met predefined criteria for accuracy, precision, and reliability. Parallelism was confirmed for the 20 mg pooled sample from Subject 1 (*F*_1,6_ = 0.68, *p* = 0.44), indicating that the dilution series behaved similarly to the assay standard curve (Fig. S1). For a 10 mg pooled sample from Subject 1, parallelism was only marginally supported (*F*_1,6_ = 2.45, *p* = 0.17), indicating better performance at 20 mg. Mean spike recovery was 90.96 *±* 11.46% (Fig. S2), and observed concentrations were strongly correlated with expected values (*r* = 0.996, *p* = 0.004). We ran a total of 5 plates, with an inter-assay CV of 2.13%. Intra-assay CVs ranged from 0.13% to 8.6%, with an average of 2.63%. Because our main focus was raw assay behavior, results are reported as binding percentages and by plate. Binding percentages allow direct comparison to the standard curve and show whether samples fell within the optimal range of the assay; higher binding percentages indicate lower cortisol concentrations.

### 3.1. Spike-and-subtraction method

If the spike-and-subtraction method worked as intended, adding the spike should shift all dilutions along the assay curve while preserving the relative differences among the original samples, so that the spiked dilution curve tracks the underlying differences among them. Fig. 1A shows that these expectations are not met. Instead, all spiked dilutions clustered within the same range of binding values and overlapped with the spike-alone control: despite starting with different endogenous cortisol concentrations, the serial dilutions were indistinguishable once the spike was added. This pattern indicates that the spike, rather than the endogenous cortisol, drives the observed signal.

**Figure 1:**
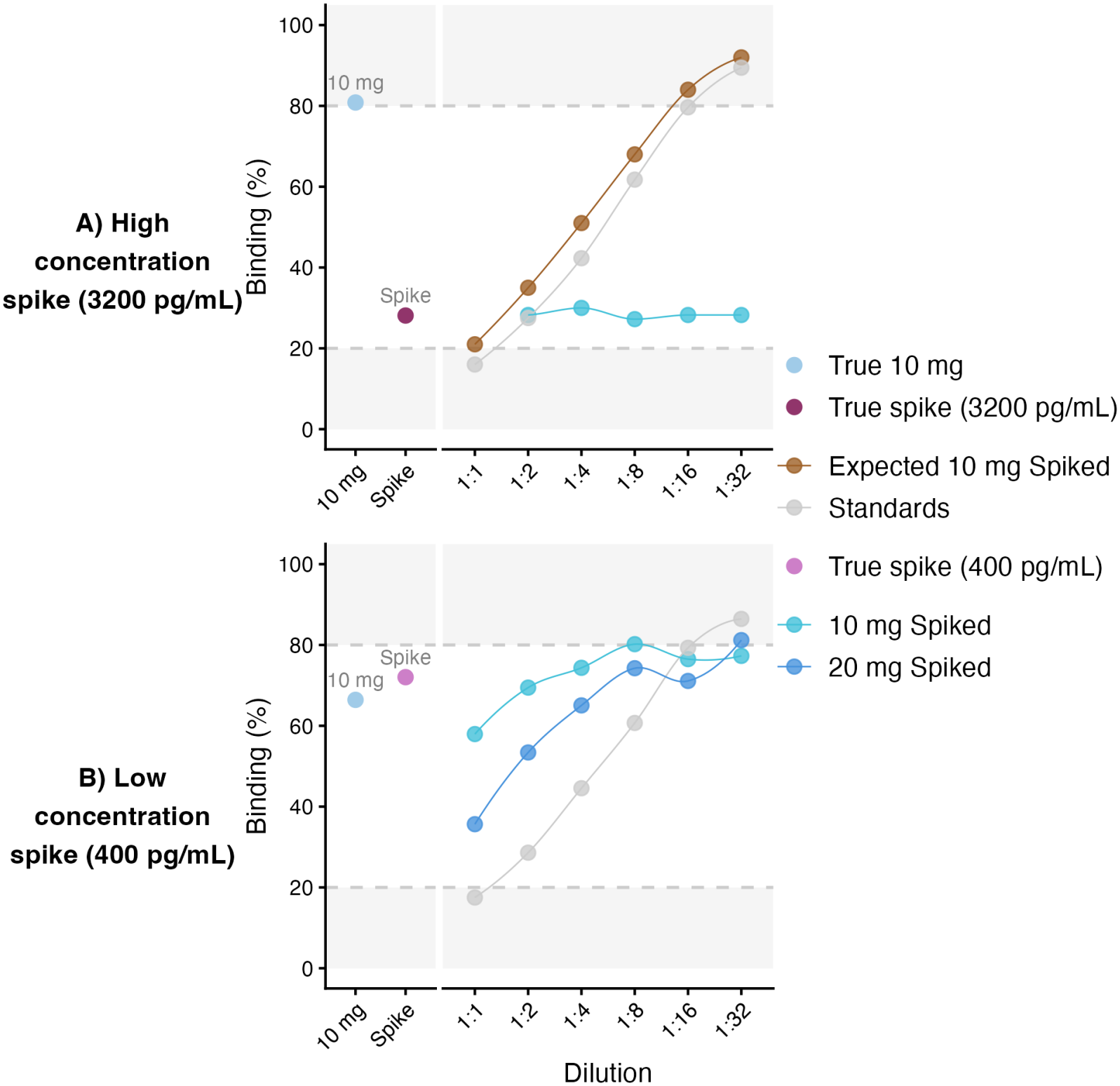
The spike-and-subtraction method fails when the spike is highly concentrated, as proposed in Nist et al. (2020). (A) shows expected and observed binding percentage for a spiked 10 mg sample. Note that observed spiked serial dilutions cluster around the same binding percentage, therefore not reflecting endogenous cortisol variation in the sample. (B) shows observed results using a low-concentration spike for a 10 mg and a 20 mg sample. The serial dilution for both these cases behaves as expected. A and B show separate plates, using separately generated standard curves (gray). Higher binding percentages indicate lower cortisol concentrations.

To avoid the floor effect (signal suppression) caused by the low binding (high concentration) of standard 1, we tested a more diluted spike (400 pg/mL, standard 4) on samples of 10 and 20 mg. This diluted spike brought the samples to a more reliable portion of the curve without removing the pre-existing variation in concentration between samples (Fig. 1B), and showed closer parallelism between the standard curve and the spiked serial dilutions for the 20 mg sample than for the 10 mg sample. Together, these results indicate that spike-and-subtraction is highly sensitive to spike concentration and, when implemented with a high-concentration spike, obscures endogenous variation rather than recovering it.

### 3.2. Traditional method

For Subject 1, the 20 mg extract produced binding values that fell within the standard curve, yielding hair cortisol concentrations that were biologically plausible and internally consistent (i.e., the serial dilution curve was parallel to the standard curve). The same procedure with Subject 3 produced markedly different results: despite using the same mass, Subject 3’s samples fell outside the calibrated range of the assay, with binding values that could not be reliably converted to cortisol concentrations (Fig. 2). Identical hair masses can therefore produce very different assay behavior across individuals, even under identical extraction and assay conditions.

**Figure 2:**
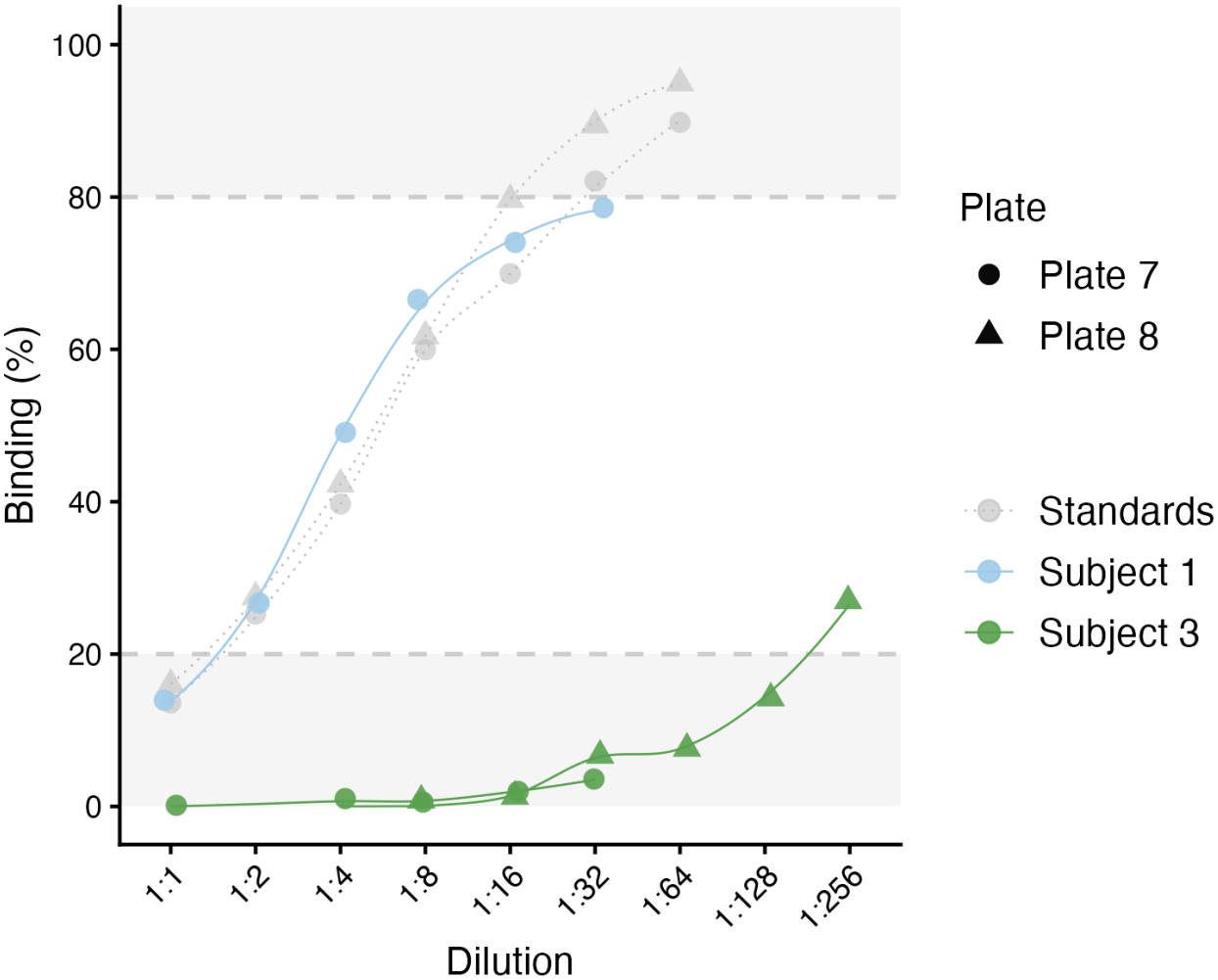
Sample dilution to bring them into the measurable range of the curve (20–80%) works for Subject 1, but not for Subject 3. Note that Subject 3 only falls within the curve after eight dilutions, which would mean the endogenous cortisol concentration is unrealistically high.

Following common practice, we diluted the sample to bring it into the measurable range. Subject 3’s sample fell within the measurable range only after eight sequential two-fold dilutions (1:256), which, after correcting for dilution, gave a biologically implausible cortisol concentration (6,321 pg/mg; Fig. 2). Dilution brought Subject 3’s samples nominally within the standard curve, but the back-calculated concentrations show that dilution alone did not rescue assay performance.

### 3.3. Number of strands

To evaluate whether hair strand number influences assay behavior independently of hair mass, we standardized all strands to a 3 cm proximal segment and excluded shorter strands. Across four subjects, we quantified hair mass and strand count and examined binding percentage as a function of each (Fig. 3). For a given mass, strand count differed substantially across individuals (Table S2). For example, Subject 3 required more strands to reach 20 mg than Subject 1, consistent with a lower mean strand mass. Equal hair masses therefore did not represent equivalent physical samples across individuals, which means that unless cortisol is evenly spread across the hair shaft, the number of strands may be a more accurate measure of cortisol deposition than total hair mass. Within each individual, however, the relationship between binding percentage and strand count was similar to the relationship with mass (Fig. 3), indicating that the two variables remain closely dependent and both carry information relevant for normalization.

**Figure 3:**
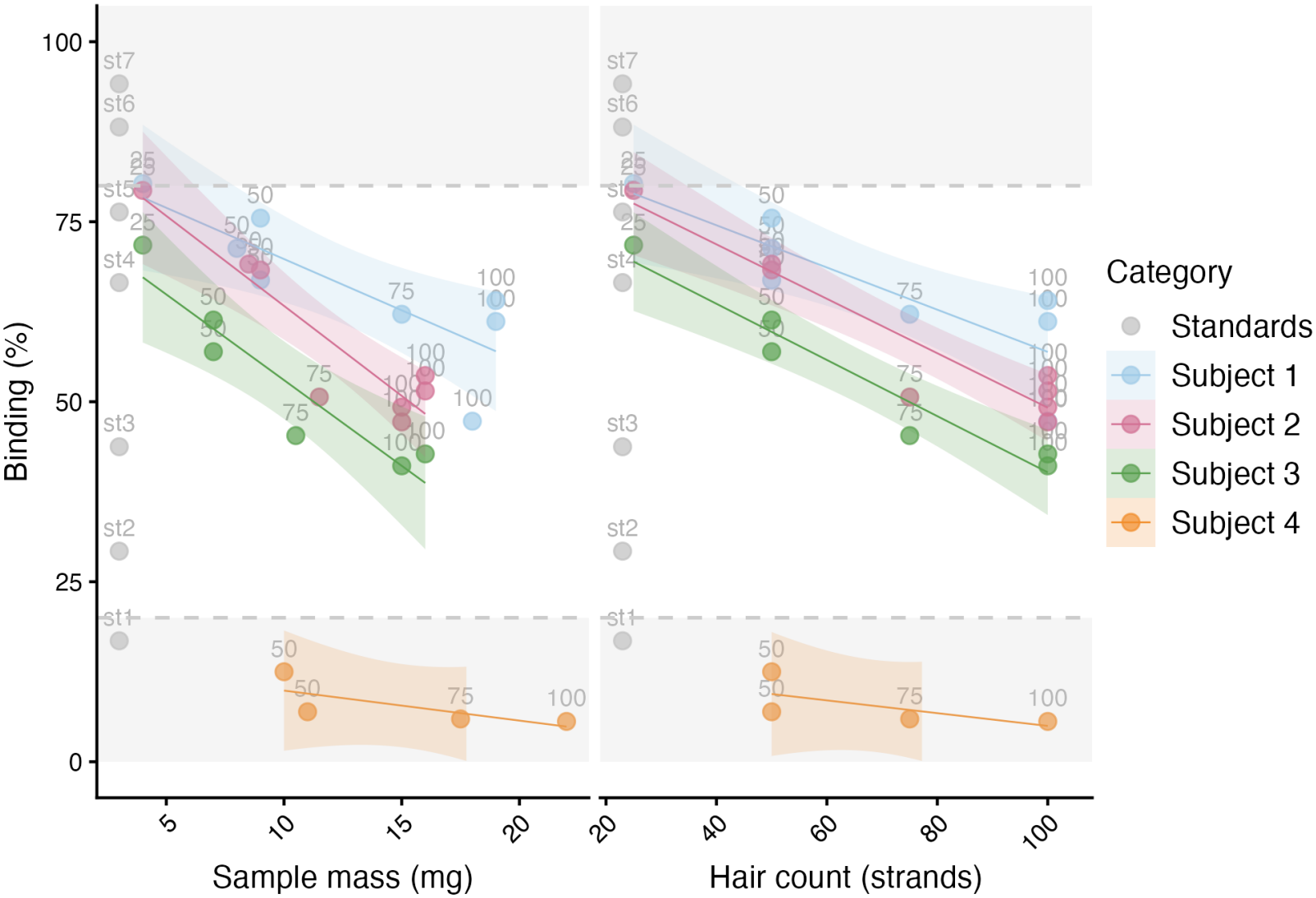
Samples with the same number of strands (grey labels) have very different mass. For each individual, the relationship between binding percentage is similar with sample mass (left panel) and with hair strand count (right panel).

Each subject showed a distinctive pattern consistent with differences in endogenous cortisol content: Subject 3 had more cortisol than Subject 2, and Subject 2 more than Subject 1 (Fig. 3). After length standardization, Subject 3’s samples spanning 4–16 mg produced binding percentages within the standard curve, indicating interpretable assay behavior across this mass range. This contrasts with the 20 mg samples, which produced binding values outside the curve even after a 1:256 dilution. A two-fold dilution of a 20 mg extract should produce binding values similar to an undiluted 10 mg extract, but this equivalence was not observed, suggesting non-linear assay behavior at higher hair masses, consistent with saturation effects and/or mass-dependent matrix interference that dilution does not fully correct. All samples from Subject 4 fell outside the curve, suggesting very high cortisol concentrations relative to samples of comparable mass from other subjects; Subject 4 was tied with Subject 1 for the largest strands, by both cross-sectional area and mass per strand, but had the most variable strand size (Table S2).

To further evaluate mass-dependent bias, we examined final cortisol concentrations as a function of mass per strand, normalized by mass and by strand count (Fig. 4). While some individuals produced interpretable estimates at higher hair masses, others showed pronounced mass-dependent bias, so no single mass performed uniformly across subjects. For Subjects 1 and 3, final cortisol concentrations (pg/mg) decreased systematically with increasing hair mass.

**Figure 4:**
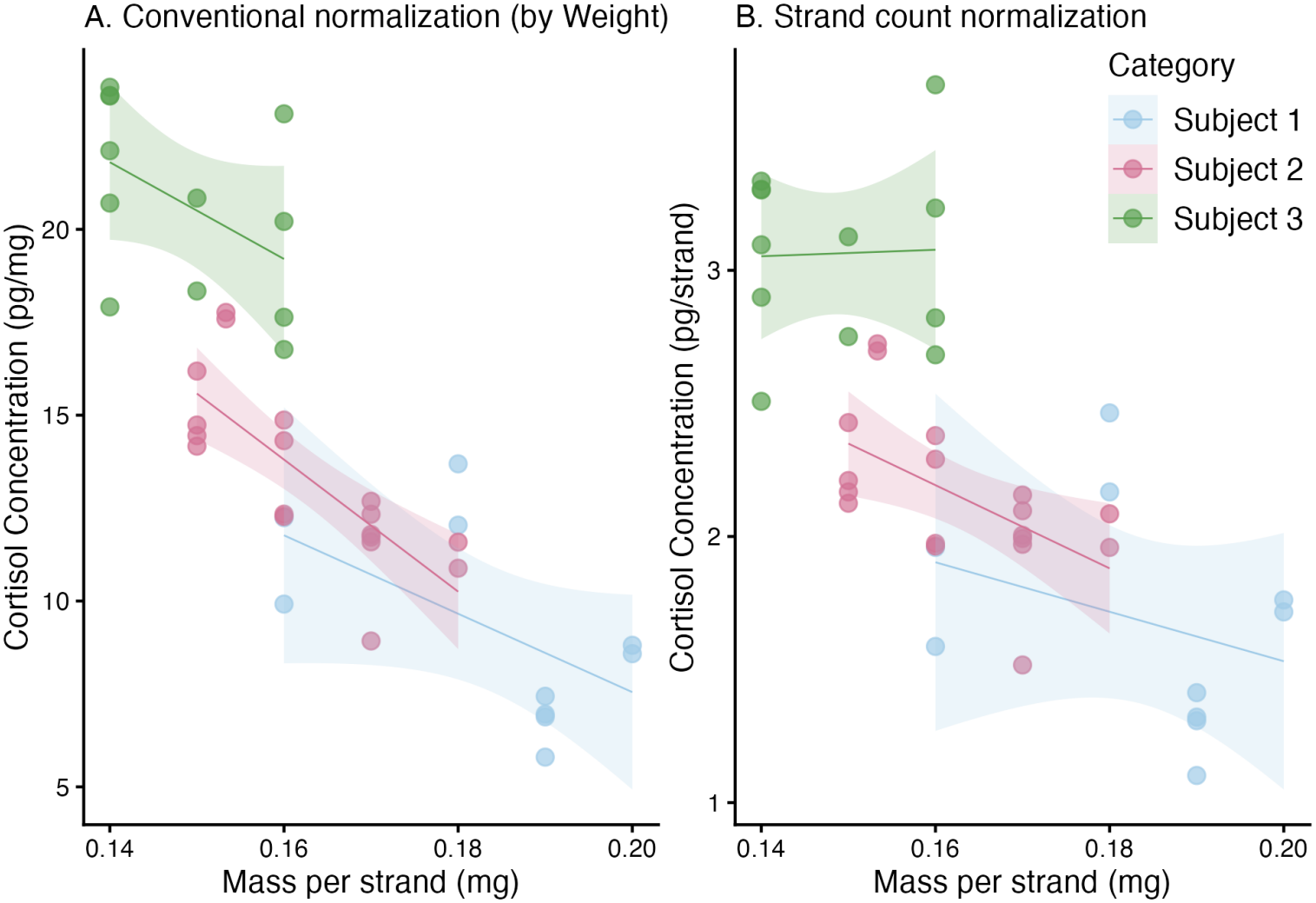
Cortisol calibrated by strand number is better than cortisol calibrated by mass. (A) indicates cortisol concentration by mass (pg/mg) as a function of the size of each strand of hair (mass per strand). Note the smaller the hair strand, the more concentrated the cortisol is per mg. By contrast, (B) indicates cortisol concentration by strand (pg/strand) as a function of the size of each strand of hair (mass per strand). Note that the size of the hair strand matters far less (particularly for Subject 3 where the slope is flat) than the number of strands. Final concentration values by milligram (A) using conventional sample weight normalization (*HCC_w_* = (*A × C/D × E × F*)*/B* = pg/mg), and by hair strand (B) normalizing strand count (*HCC_strand_* = (*A × C/D × E × F*)*/N* = pg/strand).

## 4. Discussion

This study examined whether variation in hair cortisol concentrations obtained using ELISA reflects biological differences or methodological artifacts introduced during sample processing and normalization. We found that two analytical strategies, the spike-and-subtraction approach for low-mass samples and the standard practice of mass-based normalization, can produce misleading results under some conditions. The spike-and-subtraction method proposed by Nist et al. (2020) to rescue low-mass samples did not reliably recover endogenous cortisol signals in adult hair, as the added spike frequently dominated assay output and obscured underlying variation (Fig. 1). In addition, inter-individual differences in hair morphology, particularly the number of strands contained within a given hair mass, emerged as an important factor influencing assay behavior and the interpretability of HCC measurements. Our results also suggest that studies may be using sample masses that do not fall within the linear portion of the curve. Together, these findings suggest that commonly used approaches for hair cortisol quantification may introduce systematic bias and limit cross-individual comparability.

### 4.1. Spike-and-subtraction method for adult samples

This is the first formal evaluation of the method adjustment proposed by Nist et al. (2020). The approach assumes that the spike shifts the sample along the assay curve in a predictable and additive way, and that it does not alter the relationship between binding percentage and endogenous cortisol concentration. Our results show that in adult hair samples, a high-concentration spike can overwhelm the endogenous signal (Fig. 1), so that the measured signal is largely determined by the spike itself and subtraction cannot recover the original cortisol concentration. Spike concentration must therefore be carefully calibrated for each study, and spike-based approaches may not provide a general solution for low-mass hair samples. In our case, a more diluted spike improved the performance of the method.

### 4.2. Caveats of mass-based normalization and inter-individual comparability

Our results challenge an assumption intrinsic to mass-based normalization: that equal hair masses represent comparable biological substrates across individuals. Hair strands differ in diameter, density, and internal structure, so the same mass can contain very different numbers of strands and, potentially, different cortisol content. Subject 3, for instance, required substantially more strands to reach 20 mg than Subject 1, consistent with a combination of thinner and shorter strands. The traditional method failed to produce interpretable results for Subject 3 using 20 mg samples (Fig. 2), suggesting that this compositional difference, rather than endogenous cortisol alone, drove the assay failure.

Incorporating strand count and standardizing strand length revealed that Subject 3 contained substantially more strands per unit mass than other individuals, which likely inflated hormone measurements and compromised inter-individual comparability. Notably, once strand length was standardized, Subject 3’s samples fell within the assay curve. We hypothesize that excluding shorter strands produced a sample in which strands had higher mass relative to cortisol content, effectively reducing the number of cortisol-contributing units per milligram. These findings suggest that mass normalization obscures meaningful diversity in sample composition. The lack of association between sample weight and strand count has been noted previously (Moody et al., 2023), and differences in hair texture, color and structure have been proposed as sources of variability in extraction efficiency (Rippe et al., 2016; Slominski et al., 2015), though the specific implications for HCC measurement had not been tested prior to this study. We also observed differences in how hair from different individuals pulverized and was exposed to methanol during extraction, which may contribute to these patterns (Supplementary Note S1).

### 4.3. Strand count as a biologically meaningful unit

Mass normalization assumes that cortisol is distributed uniformly across hair material, such that any milligram of hair represents an equivalent biological sample. However, hair follicles act as peripheral HPA axes capable of local cortisol synthesis independently of systemic output (Ito et al., 2005; Slominski et al., 2008). A milligram of hair composed of many thin strands may therefore contain more cortisol-producing or cortisol-incorporating units than a milligram composed of fewer thick strands, and under follicle-level regulation the two samples would not be biologically equivalent, even at identical mass. Strand count, in this framework, serves as a morphological correction that approximates the number of independent cortisol-contributing units in the sample. To our knowledge, this is the first study to examine HCC by strand, and no prior study has formally tested whether equal hair masses represent equivalent biological substrates across individuals differing in hair morphology. We acknowledge that this hypothesis is speculative; testing it would require comparing cortisol content in individually isolated strands from the same individual, ideally alongside follicle-level measures of local glucocorticoid synthesis.

### 4.4. Assay linearity and mass-dependent behavior

Our results indicate that higher hair masses can compromise assay performance through saturation effects and matrix interference that dilution does not fully correct. Linearity could not be achieved for Subject 3 at 20 mg: a two-fold dilution failed to produce binding values equivalent to an undiluted 10 mg extract. This extends a concern previously documented at the lower end of the mass range: Moody et al. (2023) found that 5 mg samples yielded artificially elevated cortisol concentrations and may be inadequate for reliable quantification. Together, these findings suggest that assay linearity is vulnerable at both extremes of the mass range. Larger hair masses may carry more matrix elements that interfere with antibody binding, and methanol extraction may become less efficient per mg at higher loads. Notably, only 24% of studies quantifying hair steroid concentrations report linearity assessments (Maher et al., 2025), so the reliability of data produced in most studies remains unknown. Based on the loss of dilutional equivalence at higher masses, we defined a conservative upper limit of approximately 10 mg for reliable quantification under the current assay conditions, while recognizing that higher masses may still be valid for select samples.

### 4.5. Additional sources of variance

Variation in hair growth rate is an additional source of bias not corrected by mass- or strand-based normalization. Human scalp hair grows on average approximately 1 cm per month, but reported ranges span from 0.6 to 3.35 cm per month (Harkey, 1993), so the same 3 cm segment can capture meaningfully different exposure windows across individuals. The hair growth cycle is regulated by multiple factors including glucocorticoids, androgens, thyroid hormone, inflammation, nutrition, and stress (Natarelli et al., 2023), any of which could introduce additional inter-individual variation in what a fixed-length segment represents. Cortisol has been shown to disrupt follicle cycling by reducing proteoglycan synthesis and increasing follicle breakdown (Thom, 2016), raising the possibility that elevated HCC could partly reflect a longer accumulation window due to disrupted growth rather than higher cortisol exposure per unit time. However, a study in rhesus macaques found no significant correlation between hair growth rate and HCC within the non-stress range (Dettmer et al., 2023); whether this holds in humans remains an open question. Finally, most studies likely analyze samples in which strand length varies within the same replicate, so some strands may represent shorter exposure windows than intended, a source of within-sample heterogeneity that is rarely acknowledged.

### 4.6. Implications

The methodological issues documented here have direct consequences for how HCC data are collected, analyzed, and interpreted. When samples fall outside the assay’s measurable range, the standard practice is to dilute them and multiply the resulting value by the dilution factor (Thermo Fisher Scientific, n.d.). In our case, this approach failed: after multiple dilutions, Subject 3’s cortisol concentration exceeded reported reference ranges for healthy adults by more than 14-fold (Garcia-Leon et al., 2018; Igboanugo et al., 2024). When dilution fails to recover biologically plausible values, the most common response is sample exclusion. Because most studies have limited access to additional hair from the same individual, this can lead to reduced sample sizes and systematic bias. One large-scale study excluded 18% of potential participants due to insufficient hair (*<* 7.5 mg), discarded an additional 9% of data due to low sample weight, and excluded a further 2% as statistical outliers (Abell et al., 2016). This type of attrition may be particularly consequential in studies using self-collected samples, in which a larger proportion of samples does not reach analyzable weights or lengths (Gatny et al., 2026). If samples like Subject 3’s are routinely excluded, studies keep only the most common ranges of variation and lose the ability to generate good-quality data from diverse populations or from individuals with exceptionally high hormone concentrations.

Beyond sample exclusion, our findings draw attention to the broader challenge of variance decomposition in HCC research. Even when samples are successfully processed, a substantial proportion of variance in HCC may reflect non-biological factors (Greff et al., 2018). Hair washing frequency alone has been reported to explain 19% of the variance in HCC, while established measures of HPA axis activity explained only 23% (Abelson et al., 2026), so methodological and behavioral factors can account for nearly as much variation in HCC as the biological signal the measure is intended to capture.

Improving inter-individual comparability will likely require moving beyond mass as the sole normalization metric and including objective hair morphology measurements. Some studies include hair type as a covariate, but these classifications are often subjective and fail to capture continuous variation in strand structure. Moreover, many studies conflate racial categories with hair morphology without accounting for the substantial within-group variation (Moody et al., 2023). Our data demonstrate this point: Subjects 3 and 4, both of whom would be racialized as Black and classified as having coily hair, sit at opposite ends of our sample: Subject 3 had the smallest strands by both mass and cross-sectional area, while Subject 4 was tied with straight-haired Subject 1 for the largest (Table S2). Standardized methods for measuring hair cross-sectional geometry have been proposed (Lasisi et al., 2021), and computational approaches could enable more objective, scalable characterization of hair morphology without compromising sample integrity.

Across our analyses, assay performance depended jointly on hair mass, individual characteristics, and how samples were brought into the measurable range. No single mass guaranteed reliable quantification across individuals; instead, reliable estimation appeared to depend on maintaining samples within a subject-specific window that preserves linear assay behavior.

### 4.7. Limitations

This study is exploratory, and several limitations should be acknowledged. First, our sample size is small, and findings should be interpreted as preliminary evidence that requires replication in larger, more diverse samples before it can inform methodological standards for the field. Second, our critique is specific to ELISA-based quantification; whether similar patterns emerge with LC-MS or other analytical approaches remains to be tested. Third, while strand count showed promise as a complementary normalization metric, manual counting is time-intensive and impractical at scale; computational or imaging-based approaches could automate this process. Fourth, although associations between ELISA-derived HCC and some indicators of HPA axis activity have been reported, it is unclear whether hair morphology was controlled for in those validation studies. If morphological variation systematically influences assay output, previously reported correlations between HCC and biological outcomes may not hold across the full range of hair phenotypes present in human populations. Fifth, we did not account for inter-individual differences in hair growth rate, so a 3 cm segment may not represent a comparable temporal window across participants. Finally, the mechanisms by which cortisol is incorporated into the hair shaft remain incompletely understood and likely vary across individuals, an additional layer of complexity that neither mass- nor strand-based normalization alone can resolve.

## 5. Conclusion

Our results join the growing call to measure and interpret HCC with caution. The use of HCC as a biomarker of stress relies on the assumption that cortisol incorporation in hair reflects systemic cortisol exposure, yet the mechanisms mediating this process remain poorly understood. Different assessments of HPA activity show limited correspondence with HCC values, and more research is needed to understand what HCC actually captures: long-term stress exposure, the intensity of short-term stressors, individual sensitivity, or reactivity to stress.

Our findings highlight several specific sources of methodological bias that are not yet routinely addressed in the literature. Hair mass remains an imperfect proxy because it does not account for morphological features that determine how much biological material is present per milligram. Spike-based protocols are sensitive to concentration calibration and may not transfer reliably across populations with different hair morphologies. Assay linearity cannot be assumed to hold uniformly across individuals. To improve the reproducibility and comparability of HCC research, we recommend that studies routinely report hair morphological characteristics alongside cortisol measurements, assess assay linearity on a per-individual basis rather than assuming it holds across the sample, and re-validate spike protocols before applying them to populations that differ from those in which the method was originally developed.

## Ethics statement

The study was approved by the University of Michigan Institutional Review Board (HUM00282062). All participants provided written informed consent.

## CRediT authorship contribution statement

**Paloma Contreras:** Conceptualization, Methodology, Investigation, Formal analysis, Data curation, Visualization, Writing – original draft. **Yemko Pryor:** Methodology, Writing – review and editing. **Samantha Muller:** Investigation, Writing – review and editing. **Jacinta C. Beehner:** Methodology, Writing – review and editing. **Tina Lasisi:** Conceptualization, Supervision, Resources, Writing – review and editing.

## Data availability

The data are provided as Supplementary Data (CSV files). Analysis code is available at https://github.com/lasisilab/HairCortMethods.

## Declaration of generative AI and AI-assisted technologies in the manuscript preparation process

During the preparation of this work the authors used Claude (Anthropic) to help write analysis code and to suggest edits for length and journal formatting. After using this tool, the authors reviewed and edited the content as needed and take full responsibility for the content of the published article.

## Supporting information

Supplementary Data: spike recovery (Figure S2) [CSV]

Supplementary Data: parallelism, plate 7 (Figure S1) [CSV]

Supplementary Data: all ELISA plate results [CSV]

Supplementary Data: inter-assay precision [CSV]

Supplementary Data: intra-assay precision [CSV]

## Supplementary Material

The Supplementary Material follows on pages S1–S6 and opens with its own contents page: Tables S1–S2, Figures S1–S2 and Note S1. The raw data are provided as Supplementary Data (five CSV files).

## Supplementary Material

### Contents

This supplement contains the following items, each on its own page.

**Table S1.** Sample distribution by participant and strand-count condition (p. S2).

**Table S2.** Hair sample weight by strand-count condition, and hair morphology (p. S3).

**Figure S1.** Validation: Parallelism (p. S4).

**Figure S2.** Validation: Recovery (p. S5).

**Note S1.** Methodological observations (p. S6).

**Supplementary Data.** Five CSV files, provided separately:

- Merged_ELISA_results_ALLPLATES.csv: all ELISA plate results
- CV_experiment_data.csv, CV_inter_assay.csv: intra- and inter-assay precision
- data_parallelism_plate7.csv: parallelism (Figure S1)
- Recovery_data.csv: recovery (Figure S2)

Analysis code: https://github.com/lasisilab/HairCortMethods.

**Table S1:**
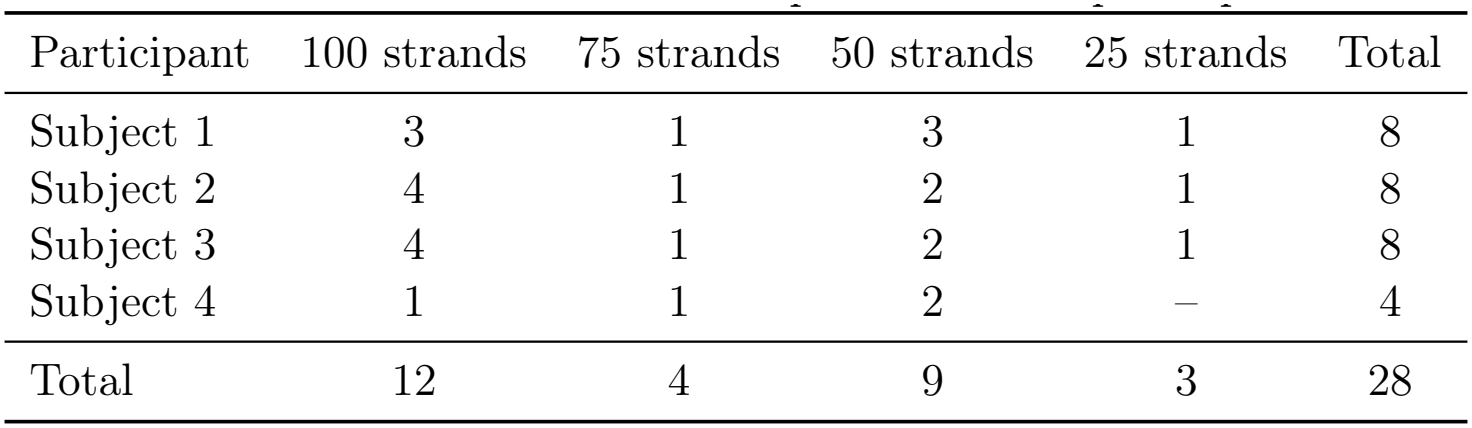
Sample distribution by participant and strand-count condition. Each cell is the number of unique hair samples processed at that strand count. All samples were run in duplicate on the ELISA. A dash indicates the condition was not completed for that participant.

**Table S2:** Hair sample weight (mg) by participant and strand-count condition, and hair morphology. Weights were recorded after washing and drying. Where a condition has more than one unique sample, the mean is shown with *n*. A dash indicates the condition was not completed for that participant. Cross-sectional area is the mean (SD) in µm^2^.

|  | Sample weight (mg) by strand count |  |  |  | Hair morphology |  |  |
| Participant | 100 | 75 | 50 | 25 | Description | Cross-sectional area | CV (%) |
|---|---|---|---|---|---|---|---|
| Subject 1 | 18.7 (*n*=3) | 15 | 8.7 (*n*=3) | 4 | Straight | 6533.5 (1096.9) | 16.8 |
| Subject 2 | 15.5 (*n*=4) | 11.5 | 8.8 (*n*=2) | 4 | Straight | 4358.6 (459.9) | 10.6 |
| Subject 3 | 14.8 (*n*=4) | 10.5 | 7 (*n*=2) | 4 | Coily | 3620.1 (564.4) | 15.6 |
| Subject 4 | 22 | 17.5 | 10.5 (*n*=2) | – | Coily | 6423.7 (2243.1) | 34.9 |
| Overall mean | 16.6 | 13.6 | 8.7 | 4 |  | 5234.0 | 19.5 |

**Figure S1.**
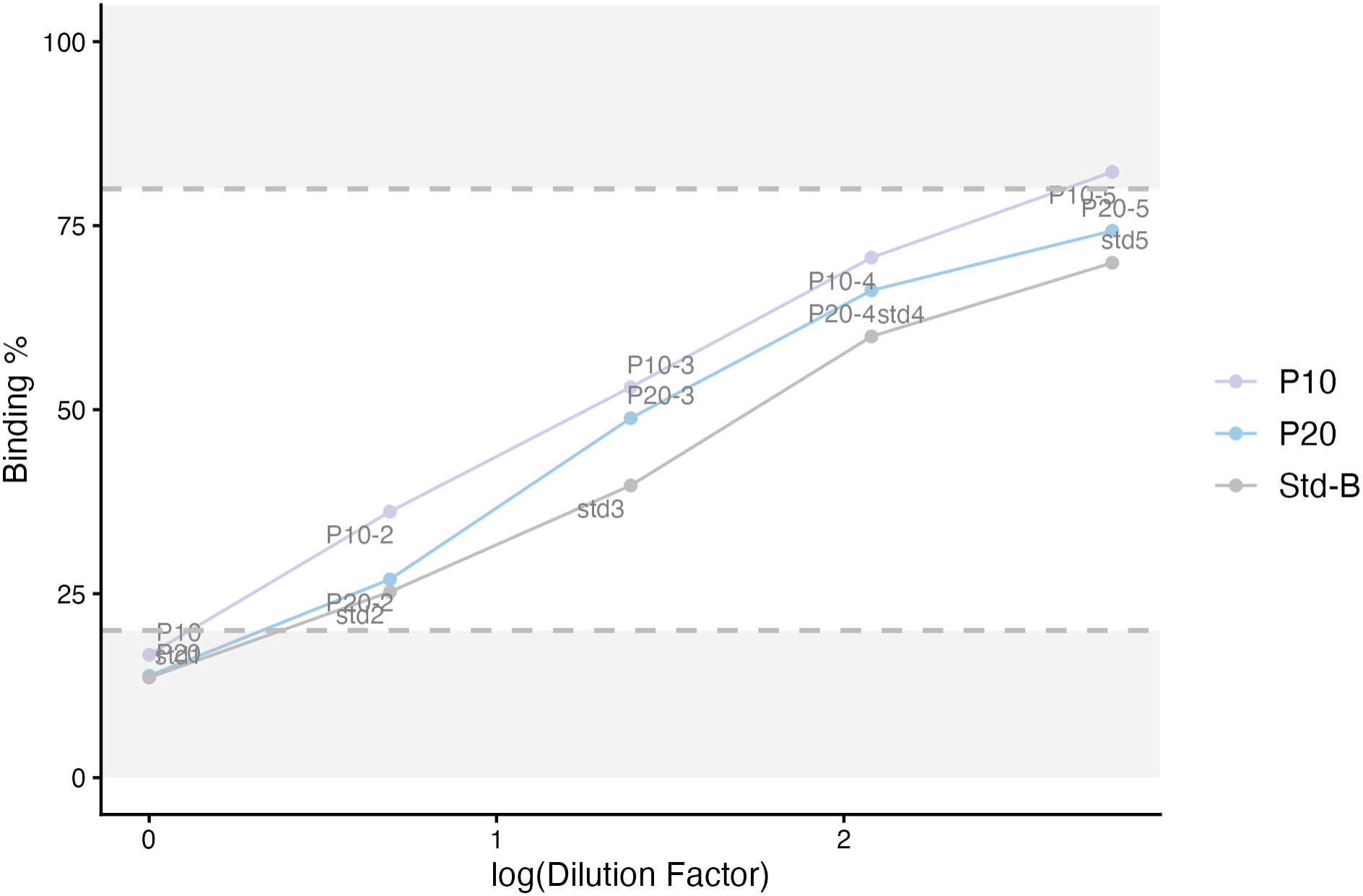
**Validation: Parallelism**

**Figure S2.**
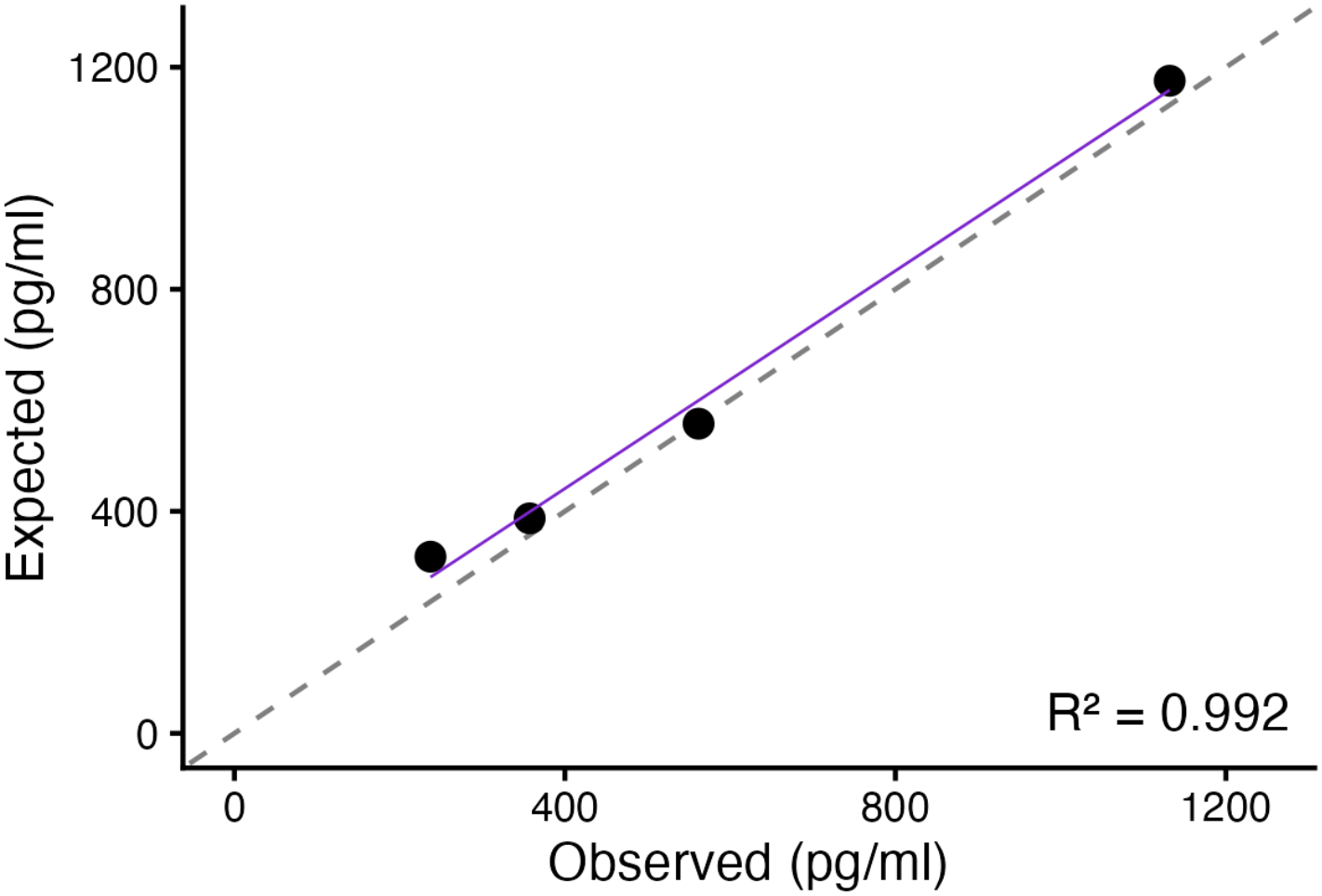
**Validation: Recovery**

### Note S1. Methodological observations

Hair mass and hair morphology affected how samples behaved during preparation and extraction, potentially reducing cortisol extraction efficiency. Using more than 30 mg of hair markedly reduced the efficiency of the pulverization steps: samples did not pulverize homogeneously, even after additional cycles. Hair from different individuals also reached different levels of pulverization at the same mass. Opening the tube to inspect pulverization is not recommended, as hair static can lead to sample loss, and external inspection was not sufficient either, because unpulverized strands are difficult to see in a reinforced tube.

Varying exposure to methanol due to differences in hair mass is a source of variation not commonly addressed in the literature. Larger samples were not homogeneously exposed to methanol during extraction, particularly when tubes were kept vertical. This may amplify the reduction in extraction efficiency for larger samples and may explain some of the results described here. Although some studies use fixed weights for all samples, many use whatever mass is available or do not report differences in sample mass; masses range from 2.5 mg to 50 mg (Gray et al., 2018). If extraction efficiency depends on pulverization and methanol exposure, studies may report higher cortisol concentrations for individuals with lower-weight samples and thinner hair strands, regardless of their endogenous cortisol content, even after mathematically controlling for differences in weight.

Two qualitative observations are relevant. First, obtaining 20 mg from Subject 3 required many more strands than from Subject 1, indicating clear differences in hair diameter and density. Second, Subject 3’s hair pulverized into a much finer powder, increasing the surface area exposed to methanol. Together, these observations suggest that hair morphology, specifically strand thickness and pulverization behavior, can increase extraction efficiency and apparent cortisol yield per milligram of hair, pushing Subject 3’s samples outside the assay’s calibrated range even when nominal mass is held constant. The lack of parallelism in Subject 3’s data reinforces this conclusion, and suggests that some individuals’ hair will not produce valid estimates under protocols that treat weight as the primary input.

## References

Abdulateef, D.S., 2021. Scalp hair sweating as a predictor of hair cortisol level in human compared to obesity and other confounders. Scientific Reports 11, 24160. URL: https://www.ncbi.nlm.nih.gov/pmc/articles/PMC8683402/, doi:10.1038/s41598-021-02223-0.

Abell, J.G., Stalder, T., Ferrie, J.E., Shipley, M.J., Kirschbaum, C., Kivimäki, M., Kumari, M., 2016. Assessing cortisol from hair samples in a large observational cohort: The whitehall II study. Psychoneuroendocrinology 73, 148–156. URL: https://www.sciencedirect.com/science/article/pii/S0306453016304619, doi:10.1016/j.psyneuen.2016.07.214.

Abelson, J.L., Clark, S.L., Sánchez, B.N., Mayer, S.E., Stalder, T., Liberzon, G., Briggs, H., Rajaram, N., Liberzon, I., 2026. Does hair cortisol concentration reflect measurable regulatory biology of the HPA axis in healthy humans? Psychoneuroendocrinology 187, 107778. URL: https://www.sciencedirect.com/science/article/pii/S0306453026000375, doi:10.1016/j.psyneuen.2026.107778.

Dettmer, A.M., Novak, M.A., Meyer, J.S., 2023. Are hair cortisol levels dependent on hair growth rate? a pilot study in rhesus macaques. General and comparative endocrinology 340, 114308. URL: https://pmc.ncbi.nlm.nih.gov/articles/PMC10330586/, doi:10.1016/j.ygcen.2023.114308.

Garcia-Leon, M.A., Peralta-Ramirez, M.I., Arco-Garcia, L., Romero-Gonzalez, B., Caparros-Gonzalez, R.A., Saez-Sanz, N., Santos-Ruiz, A.M., Montero-Lopez, E., Gonzalez, A., Gonzalez-Perez, R., 2018. Hair cortisol concentrations in a spanish sample of healthy adults. PLOS ONE 13, e0204807. URL: https://journals.plos.org/plosone/article?id=10.1371/journal.pone.0204807, doi:10.1371/journal.pone.0204807.publisher: Public Library of Science.

Gatny, H., Axinn, W., Ghimire, D., West, B.T., Hermosilla, S., Pradhan, S., Dixit, S., Chaudary, I., 2026. Bias in hair cortisol measures for psychological stress: Self vs. professional collection. Psychoneuroendocrinology 186, 107775. URL: https://www.sciencedirect.com/science/article/pii/S030645302600034X, doi:10.1016/j.psyneuen.2026.107775.

Greff, M.J., Levine, J.M., Abuzgaia, A.M., Elzagallaai, A.A., Rieder, M.J., van Uum, S.H., 2018. Hair cortisol analysis: An upyear on methodological considerations and clinical applications. Clinical Biochemistry URL: https://linkinghub.elsevier.com/retrieve/pii/S0009912018307306, doi:10.1016/j.clinbiochem.2018.09.010.

Harkey, M.R., 1993. Anatomy and physiology of hair. Forensic Science International 63, 9–18. URL: 10.1016/0379-0738(93)90255-9.

Huthsteiner, K., Finke, J.B., Peters, E.M.J., Kleinke, K., Klucken, T., Stalder, T., 2025. What is the best sampling region for endocrine hair analysis? a comparison between the posterior vertex and occipital region and recommendation for standardization. Psychoneuroendocrinology 177, 107457. URL: https://www.sciencedirect.com/science/article/pii/S0306453025001805, doi:10.1016/j.psyneuen.2025.107457.

Igboanugo, S., O’Connor, C., Zitoun, O.A., Ramezan, R., Mielke, J.G., 2024. A systematic review of hair cortisol in healthy adults measured using immunoassays: Methodological considerations and proposed reference values for research. Psychophysiology 61, e14474. doi:10.1111/psyp.14474.

Ito, N., Ito, T., Kromminga, A., Bettermann, A., Takigawa, M., Kees, F., Straub, R.H., Paus, R., 2005. Human hair follicles display a functional equivalent of the hypothalamic-pituitary-adrenal (HPA) axis and synthesize cortisol. The FASEB Journal 19, 1332–1334. URL: https://onlinelibrary.wiley.com/doi/abs/10.1096/fj.04-1968fje, doi:10.1096/fj.04-1968fje. _eprint: https://faseb.onlinelibrary.wiley.com/doi/pdf/10.1096/fj.04-1968fje.

Karlén, J., Ludvigsson, J., Frostell, A., Theodorsson, E., Faresjö, T., 2011. Cortisol in hair measured in young adults - a biomarker of major life stressors? BMC clinical pathology 11, 12. doi:10.1186/1472-6890-11-12.

Koch, S.L., Zaidi, A., González, T., Shriver, M.D., Jablonski, N.G., 2024. The trotter collection: A review of mildred trotter’s hair research and an upyear for studies of human variation. American Journal of Biological Anthropology 184, e24930. doi:10.1002/ajpa.24930.

Lasisi, T., Ito, S., Wakamatsu, K., Shaw, C.N., 2016. Quantifying variation in human scalp hair fiber shape and pigmentation. American Journal of Physical Anthropology 160, 341–352. URL: https://onlinelibrary.wiley.com/doi/abs/10.1002/ajpa.22971, doi:10.1002/ajpa.22971. _eprint: https://onlinelibrary.wiley.com/doi/pdf/10.1002/ajpa.22971.

Lasisi, T., Zaidi, A.A., Webster, T.H., Stephens, N.B., Routch, K., Jablonski, N.G., Shriver, M.D., 2021. High-throughput phenotyping methods for quantifying hair fiber morphology. Scientific Reports 11, 11535. URL: https://www.nature.com/articles/s41598-021-90409-x, doi:10.1038/s41598-021-90409-x. publisher: Nature Publishing Group.

LeBeau, M.A., Montgomery, M.A., Brewer, J.D., 2011. The role of variations in growth rate and sample collection on interpreting results of segmental analyses of hair. Forensic Science International 210, 110–116. URL: https://www.sciencedirect.com/science/article/pii/S0379073811000776, doi:10.1016/j.forsciint.2011.02.015.

Maher, P., Healy, M., Laird, E., Marunica Karšaj, J., Gao, W., Zgaga, L., 2025. The determination of endogenous steroids in hair and fur: A systematic review of methodologies. The Journal of Steroid Biochemistry and Molecular Biology 246, 106649. URL: https://www.sciencedirect.com/science/article/pii/S0960076024001973, doi:10.1016/j.jsbmb.2024.106649.

Martins-Silva, T., Martins, R.C., Murray, J., Carvalho, A.M., Rickes, L.N., Corrêa, B.d.F., Fraga, B.B., Brum, C.B., Freitas, D.F., Meyer, F.D.T., Carpena, M.X., Goularte, L.M., Gonzalez, A., Oliveira, I.O.d., Tovo-Rodrigues, L., 2025. Hair cortisol measurement: A systematic review of current practices and a proposed checklist for reporting standards. Psychoneuroendocrinology 171, 107185. doi:10.1016/j.psyneuen.2024.107185.

Meyer, J., Novak, M., Hamel, A., Rosenberg, K., 2014. Extraction and analysis of cortisol from human and monkey hair. Journal of Visualized Experiments, 50882URL: https://app.jove.com/t/50882, doi:10.3791/50882.

Moody, S.N., van Dammen, L., Wang, W., Greder, K.A., Neiderhiser, J.M., Afulani, P.A., Willette, A., Shirtcliff, E.A., 2023. Impact of hair type, hair sample weight, external hair exposures, and race on cumulative hair cortisol. Psychoneuroendocrinology 142, 105805. URL: https://pmc.ncbi.nlm.nih.gov/articles/PMC10914121/, doi:10.1016/j.psyneuen.2022.105805.

Natarelli, N., Gahoonia, N., Sivamani, R.K., 2023. Integrative and mechanistic approach to the hair growth cycle and hair loss. Journal of Clinical Medicine 12, 893. URL: https://pmc.ncbi.nlm.nih.gov/articles/PMC9917549/, doi:10.3390/jcm12030893.

Nist, M.D., Sullenbarger, B.A., Harrison, T.M., Pickler, R.H., 2020. Protocol to measure hair cortisol in low mass samples from very preterm infants. Nursing Research 69, 316–321. URL: https://journals.lww.com/10.1097/NNR.0000000000000436, doi:10.1097/NNR.0000000000000436.

R Core Team, 2026. R: A language and environment for statistical computing. R Foundation for Statistical Computing, Vienna, Austria. URL: https://www.R-project.org/.

Rippe, R.C.A., Noppe, G., Windhorst, D.A., Tiemeier, H., van Rossum, E.F.C., Jaddoe, V.W.V., Verhulst, F.C., Bakermans-Kranenburg, M.J., van IJzendoorn, M.H., van den Akker, E.L.T., 2016. Splitting hair for cortisol? associations of socio-economic status, ethnicity, hair color, gender and other child characteristics with hair cortisol and cortisone. Psychoneuroendocrinology 66, 56–64. URL: https://www.sciencedirect.com/science/article/pii/S0306453015300421, doi:10.1016/j.psyneuen.2015.12.016.

Sapolsky, R.M., Romero, L.M., Munck, A.U., 2000. How do glucocorticoids influence stress responses? integrating permissive, suppressive, stimulatory, and preparative actions. Endocrine Reviews 21, 55–89. doi:10.1210/edrv.21.1.0389.

Slominski, A., Wortsman, J., Paus, R., Elias, P.M., Tobin, D.J., Feingold, K.R., 2008. Skin as an endocrine organ: implications for its function. Drug Discovery Today: Disease Mechanisms 5, e137–e144. URL: https://www.sciencedirect.com/science/article/pii/S1740676508000266, doi:10.1016/j.ddmec.2008.04.004. publisher: Elsevier.

Slominski, R., Rovnaghi, C.R., Anand, K.J.S., 2015. Methodological considerations for hair cortisol measurements in children. Therapeutic Drug Monitoring 37, 812–820. doi:10.1097/FTD.0000000000000209.

Stalder, T., Kirschbaum, C., 2012. Analysis of cortisol in hair – state of the art and future directions. Brain, Behavior, and Immunity 26, 1019–1029. URL: https://www.sciencedirect.com/science/article/pii/S0889159112000256, doi:10.1016/j.bbi.2012.02.002.

Thermo Fisher Scientific, n.d. ELISA data analysis. URL: https://www.thermofisher.com/us/en/home/life-science/protein-biology/protein-biology-learning-center/protein-biology-resource-library/pierce-protein-methods/overview-elisa/elisa-data-analysis.html. accessed April 4, 2026.

Thom, E., 2016. Stress and the hair growth cycle: Cortisol-induced hair growth disruption. Journal of Drugs in Dermatology 15, 1001–1004.

## References

Gray, N.A., Dhana, A., Van Der Vyver, L., Van Wyk, J., Khumalo, N.P., Stein, D.J., 2018. Determinants of hair cortisol concentration in children: A systematic review. Psychoneuroendocrinology 87, 204–214. URL: https://www.sciencedirect.com/science/article/pii/S0306453017312763, doi:10.1016/j.psyneuen.2017.10.022.

